# Identification of Cardiomyocyte-Specific Cell Surface Markers

**DOI:** 10.64898/2026.12.07.770513

**Authors:** Ahmed Elghamry, Hamed El-Feky, Jorge Peña-Peña, Ivan Menendez-Montes, Hesham A Sadek

## Abstract

Identification, isolation, and targeting of cardiomyocytes depends, in many instances, on markers accessible at the cell surface, yet no such marker has been shown to be cardiomyocyte-specific when tested against the full range of human cell types. Here, we screened human single-cell data spanning 61 tissues for cardiomyocyte-enriched membrane proteins, cross-referenced the result against cardiac nuclei data covering more than 80 cardiac cell clusters, and filtered on annotated subcellular localization. The body-wide comparison narrowed specificity to a single boundary, skeletal muscle. Five candidates advanced to immunostaining of adult mouse heart: SCN5A, SGCG, CHRM2, SLC5A1 and CORIN. Only SGCG (gamma-sarcoglycan) gave strong, cardiomyocyte-restricted staining, excluded from fibroblasts, endothelium and smooth muscle at the resolution of individual apposed membranes. Gamma-sarcoglycan also carries an extracellular domain accessible in intact cells, making it suitable for labelling and targeting cardiomyocytes without permeabilization. Our results propose gamma-sarcoglycan as a cardiomyocyte-specific marker within the heart, restricted to striated muscle at the whole-body level.

## Main Text

Heart failure affects more than 64 million people worldwide and remains a leading cause of death in developed countries (Savarese et al., 2023). Progress in cardiac cell biology depends on identifying and isolating cardiomyocytes reliably, and cell-surface proteins are the only markers accessible in intact, unpermeabilized cells. The established surface markers, SIRPA and VCAM1, were validated within stem cell differentiation cultures rather than against the body as a whole (Dubois et al., 2011; Uosaki et al., 2011). SIRPA is a myeloid receptor and VCAM1 an endothelial adhesion molecule, so neither is cardiomyocyte-restricted outside that context.

We screened published datasets for cardiomyocyte-enriched membrane proteins across 62,464,283 human single cells spanning 61 tissues (CZ CellxGENE Census v2025-11-08; disease normal, primary data only), cross-referenced against 1,963,037 cardiac nuclei covering more than 80 cardiac cell types (626,500 cardiomyocytes, assigned by Cell Ontology label rather than marker scoring), followed by annotated subcellular localization filtering (Fig. 1A). Counts were normalized to CP10K and log1p-transformed. For each of 61,497 genes we computed body-wide fold enrichment (cardiomyocyte mean over non-cardiomyocyte mean), within-heart fold, and detection rates; the combined score was sqrt(mean_fold_heart x pct_fold_heart) x pct_diff, which rewards genes detected in a large fraction of cardiomyocytes rather than fold enrichment alone.

**Figure 1.**
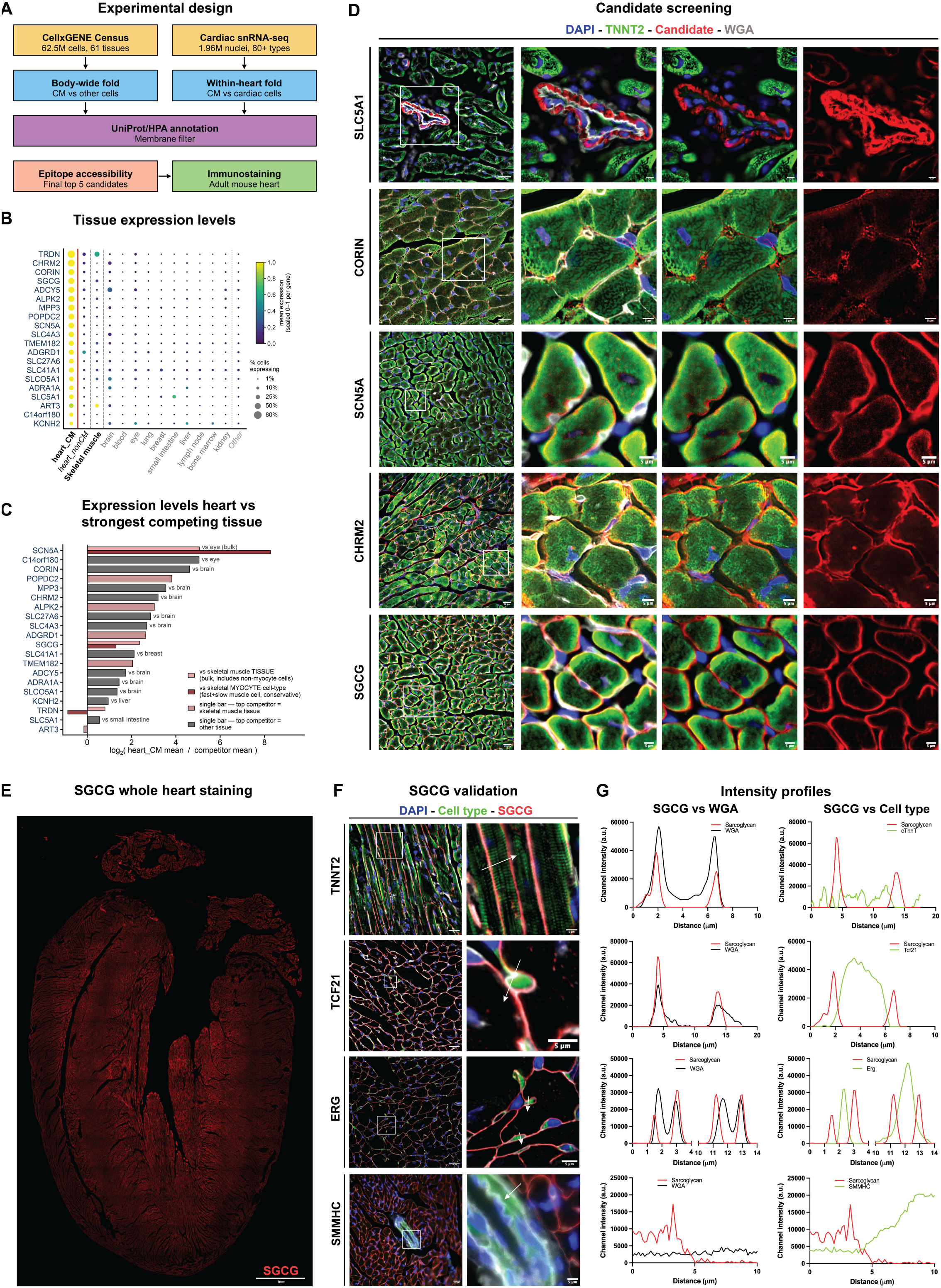
Candidate selection and screening. **A)** Schematic of the bioinformatics pipeline for analysis. **B)** Dot plot of mean expression (color scale) and detection rate (dot size, % of cells expressing) for each candidate across cardiomyocytes (heart_CM), non-cardiomyocyte cardiac cells (heart_nonCM), skeletal muscle, and additional tissue groups. **C)** Specificity fold, expressed as log2 cardiomyocyte vs competitor tissue, where the competitor is each gene’s most strongly expressing tissue. **D)** Adult mouse tissue sections stained against cardiac troponin T (TNNT2, green), candidate gene (red), plasma membrane (WGA, white) and nuclei (DAPI, blue). Scale bars indicate 20μm (main fields) and 5μm (insets). **E)** SGCG staining on adult mouse heart. Scale bar represents 1mm. **F)** Co-staining in adult mouse heart sections of SGCG (red) and cardiac cell type specific markers (TNNT2, cardiomyocytes; TCF21, fibroblasts; ERG, endothelial cells; SMMHC, smooth muscle cells; in green), plasma membrane (WGA, in white) and nuclei (DAPI, in blue). Scale bars indicate 20μm (main fields) and 5μm (insets). White arrows indicate the fluorescence intensity profile measurement direction. **G-H)** Fluorescence intensity profile measurement across arrows in B, for SGCG and WGA (G) and SGCG and the corresponding cell type marker (H).

Placing the top 20 candidates in body-wide context confirmed that the screen recovered cardiomyocyte-restricted rather than broadly expressed proteins (Fig. 1B); expression outside the heart was low for nearly all, with exceptions concentrated in skeletal muscle. Enrichment against each gene’s single strongest competing tissue (Fig. 1C) defined skeletal muscle as the specificity boundary. SCN5A remained strongly cardiac-restricted (311x over skeletal myocytes) and SGCG retained a clear cardiac preference (5x over bulk skeletal muscle), whereas TRDN and ART3 were higher in skeletal myocytes and were disqualified.

From the top 10, ALPK2 (cytoplasmic face, unverified surface exposure), MPP3 (membrane-anchored but not surface-exposed), TRDN (major domain in the sarcoplasmic reticulum lumen), POPDC2 (minimal extracellular N-terminus) and SLC27A6 (lowest body-wide fold) were removed, leaving SCN5A (score 613.1; within-heart fold 15.0), SGCG (590.2; 29.8-fold body-wide; detected in 52.3% of cardiomyocyte versus 4.2% of other cardiac nuclei), CHRM2 (21.1-fold; 66.6% detection), SLC5A1 (29.0% versus 1.7%) and CORIN (363.4; 28.9-fold; 48.7% versus 6.0%).

We tested all five by immunostaining of adult mouse heart cryosections (12 weeks, 4% paraformaldehyde, heat-induced epitope retrieval, WGA-AlexaFluor647 and DAPI, single deconvolved z-planes). SLC5A1 stained mainly vascular smooth muscle (Fig. 1D), consistent with its low non-cardiomyocyte detection rate given the scarcity of these cells. CORIN was faint at the sarcolemma and stronger in the interstitium, consistent with shedding of its ectodomain, which is detectable in plasma (Dong et al., 2010). SCN5A and CHRM2 gave cardiomyocyte-restricted membrane staining, but at detection levels suggesting they are less practical markers. SGCG gave strong, cardiomyocyte-only membrane staining and widespread expression across the heart (Fig. 1D, 1E), and as an integral component of the sarcoglycan complex it carries a 231-residue extracellular domain, a far larger accessible epitope than the short loops of SCN5A or CHRM2 (Noguchi et al., 1995).

Co-staining with TNNT2 (cardiomyocytes), TCF21 (fibroblasts), ERG (endothelium) and SMMHC (smooth muscle) confined SGCG to cardiomyocytes in every field (Fig. 1F). Line profiles drawn across the sarcolemma resolved this at the level of the individual membrane (Fig. 1G): WGA, which reports two apposed membranes, appeared as a single broad peak, whereas SGCG aligned only with its cardiomyocyte-facing flank and fell to background across the half contributed by the neighbouring cell, placing SGCG on one side of a shared interface rather than simply within a membrane compartment. SGCG peaks bounded the TNNT2-positive sarcomeric signal and were reciprocal and non-overlapping with TCF21, ERG and SMMHC.

SGCG is therefore a cardiomyocyte-specific surface marker within cardiac tissue, suitable for labelling and isolating cardiomyocytes without permeabilization. Its limitation is body-wide: SGCG is also a core sarcoglycan of skeletal muscle, where loss of function causes limb-girdle muscular dystrophy type 2C (Noguchi et al., 1995). A direct comparison in the same CellxGENE Census release gave mean expression 0.921 in cardiomyocytes (n = 608,190) versus 0.499 in skeletal myocytes (n = 243,457), a ratio of 2.46, with detection in 51.2% and 25.1% of nuclei. Fewer skeletal myocytes express SGCG detectably, so the abundance ratio understates the cardiac preference. SGCG is thus cardiomyocyte-restricted within the heart and striated-muscle-restricted body-wide, sufficient for cardiac tissue and cardiac cell preparations but not for discriminating cardiomyocytes from skeletal myocytes.

## AI use disclosure

the computational screening was performed with the assistance of a large language model (Anthropic Claude); candidate selection, all immunostaining, interpretation and conclusions are the work of the authors

## Acknowledgements

This work was supported by grants NIH 1P01HL160476-01A1, NIH R35 HL166563-01, and NIH P01HL160488 awarded to HAS.

